# Combating Nephrotoxicity: Blocking Cisplatin-Induced Pathological Endocycling in Proximal Tubular Epithelial Cells via Cell Cycle Mapping

**DOI:** 10.64898/2026.12.03.771028

**Authors:** Anuraag Bukkuri, Janet McLaughlin, Merlin Airik, Rannar Airik, Wayne Stallaert

**Affiliations:** City St George’s, University of London; University of Pittsburgh School of Medicine

**Keywords:** endocycling, cell state transitions, nephrotoxicity, chronic kidney disease, multiplexed immunofluorescence, cell cycle mapping, extinction therapy

## Abstract

**Background and objectives:** Nephrotoxicity limits the intensity and duration of potentially curative cancer treatments, a constraint particularly important for extinction therapy regimens. The risk is amplified in patients with impaired DNA damage repair (DDR), where renal sensitivity to genotoxic stress exacerbates injury and accelerates the transition from acute kidney injury (AKI) to chronic kidney disease (CKD). A major driver of therapy-induced nephrotoxicity is endocycling—a cell cycle program in which cells undergo repeated G and S phases without mitosis—promoting senescence, fibrosis, and inflammation that trigger the AKI to CKD transition. Preventing therapy-induced endocycling is therefore critical to mitigate nephrotoxicity and expand treatment options for cancer patients. Here, we use single-cell proteomics and cell cycle mapping to identify and target molecular drivers of TIE in DDR-impaired (FAN1 KO) proximal tubule epithelial cells (PTECs) to block this pathological polyploidization.

**Methodology:** Targeting pathological polyploidization requires a systematic method to visualize cellular life histories and their molecular regulators. To meet this need, we develop cell cycle mapping, a technique that combines multiplexed immunofluorescence imaging of fixed cells with manifold learning to visualize the life history of proliferating cells and proteins involved in transitions to pathological cell states.

**Results:** Using cell cycle mapping on fixed FAN1 KO PTECs treated with cisplatin, we identified molecular factors that govern pathological endocycling (Wee1, p21, p53, p27, and Cyclin E1). Validation of these targets *in vitro* demonstrated a significant reduction in TIE, restoring polyploidization frequencies to untreated control levels.

**Conclusions and implications:** By targeting Wee1, we blocked TIE in DDR-impaired PTECs. Our work positions cell cycle mapping as a powerful tool to infer cellular life histories and uncover key targetable proteins that drive pathological cell state transitions.

**Lay Summary:** Nephrotoxicity is a major side effect of chemotherapy and, especially for patients with impaired DDR pathways, can accelerate the AKI to CKD transition via endocycling. Cell cycle mapping revealed that Wee1, p21, p53, p27, and Cyclin E1 drive endocycling. *In vitro* validation experiments confirmed that targeting these molecular factors can attenuate therapy-induced endocycling in the kidney.

## BACKGROUND AND OBJECTIVES

Cancer is a disease of Darwinian evolution: Tumors are composed of populations of heterogenous cancer cells that evolve and adapt to stressful selection regimes as induced by cancer therapies^1–4^. To combat the evolution of therapeutic resistance, several (r)evolutionary cancer therapies have been developed in recent years, from adaptive therapy to double bind therapies^5–10^. Among the most ambitious are extinction therapies, which draw on principles of species extinction in ecology: Often, a first-strike will be administered to drive the tumor burden down and will be followed by a second-strike therapy to drive them into an extinction vortex^11–13^. Inherent in this paradigm is its reliance on high and prolonged doses of drug. However, treatment side effects constrain therapeutic intensity and can reduce the probability of tumor extinction.

Nephrotoxicity from DNA-damaging agents such as cisplatin chemotherapy is a primary reason for dose limitation and is especially severe in patients with defective DNA damage repair (DDR) pathways^14,15^. For instance, consider karyomegalic interstitial nephritis (KIN), a chronic kidney disease typically caused by mutations in the Fanconi-associated nuclease 1 (FAN1) gene that controls DNA repair of interstrand crosslinks and characterized by enlarged polyploid proximal tubular epithelial cell (PTEC) nuclei, leading to interstitial fibrosis and renal failure. FAN1 null mice exhibited extreme sensitivity to cisplatin compared to their wild-type counterparts: 20mg/kg cisplatin treatment led to 100% mortality within seven days compared to no mortality among the control cohort. Furthermore, chronic low-dose cisplatin (2mg/kg) induced KIN and renal failure within five weeks in FAN1 null mice, but not wild-type mice^16^. Thus, patients with such mutations may not be able to undergo intensive cancer treatment regiments such as extinction therapies.

The mechanism linking impaired DDR with adverse renal effects is a process called endocycling: When cells suffer unresolved genotoxic stress, they can undergo whole-genome duplication without entering mitosis to produce polyploid cells^17–20^. In the kidney, PTECs that undergo such pathological endocycling are associated with senescence, inflammation, and fibrosis, culminating in tubular atrophy and chronic kidney disease^21–26^. Thus, blocking therapy-induced endocycling (TIE) in DDR-impaired PTEC cells may allow us to attenuate nephrotoxicity and expand intensive cancer treatment options for such patients. In this paper, we combined single-cell proteomics with cell cycle mapping to identify Wee1, p21, p53, p27, and Cyclin E1 as key molecular regulators of therapy-induced endocycling in FAN1 KO PTECs. We show that pharmacological targeting of Wee1 *in vitro* leads to a significant reduction in TIE. Our findings not only highlight key targets for future preclinical work to reduce nephrotoxicity and expand treatment options in cancer patients with impaired DDR receiving chemotherapy but also position cell cycle mapping as a powerful tool to visualize and interrogate the proteins that govern pathological cell state transitions.

## METHODOLOGY

### Cell Cycle Mapping

To identify the key regulators involved in TIE, we performed cell cycle mapping^27^ (**Figure 1**). Alongside an untreated control, we exposed FAN1 KO PTECs to 5*µM* cisplatin for one hour followed by culture in drug-free media for 2, 4, and 7 days. We then formalin fixed and paraffin embedded these cells. We conducted iterative immunofluorescence^28^ using the CellDIVE multiplexing system (Leica Biosystems, Nussluch, Germany) to stain and image antibodies for 22 proteins involved in cell cycle transitions and polyploidization^20,29^: Cyclin D1, p53, CDK2, Aurora kinase B, pPLK1, PLK1, Wee1, pRB, CDK4, CDK1, Cyclin E1, Cyclin A2, CDK6, Cyclin B2, p16, p27, PH3, p57, RB, p21, pCHK2, and pATR.

**Figure 1:**
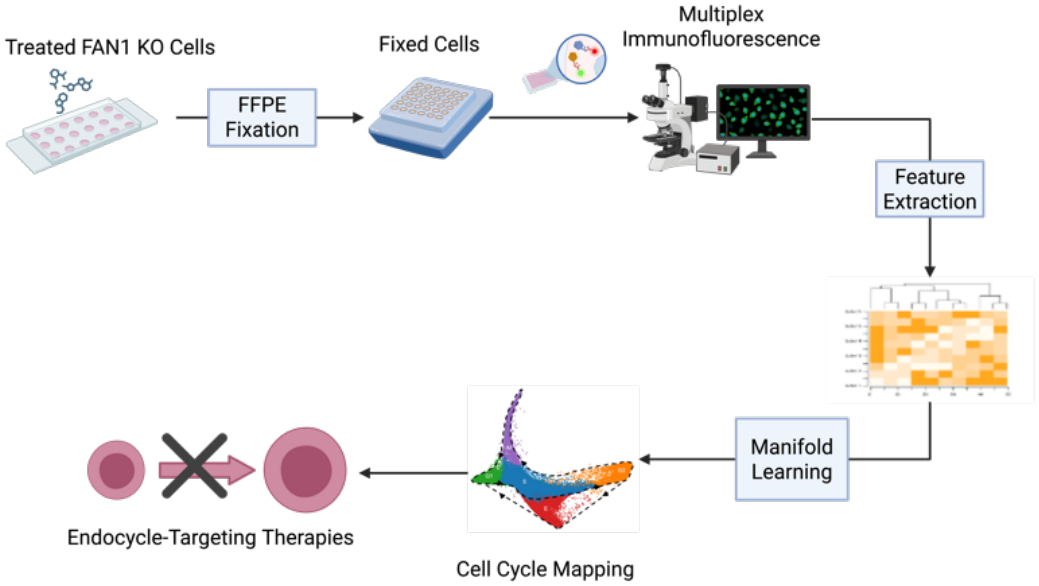
Cell Cycle Mapping Strategy Schematic. FAN1 KO cells were treated with 5µ*M* cisplatin for one hour followed by culture in drug-free medium for 2 days, 4 days, or 7 days. Cells were then formalin-fixed paraffin-embedded and stained with antibodies for key cell cycle regulators. Cells were segmented and protein levels were quantified using deep learning methods. Manifold learning was performed on this data set to visualize the progression of cells through the cell cycle in a two-dimensional embedding called a cell cycle map. This map was interrogated to identify key proteins involved in therapy-induced endocycling, which informed further in vitro validation studies. Created using Biorender.com.

Segmentation was then performed using Cellpose^30^, allowing for quantification of protein levels at a single-cell level resolution. This allowed us to obtain a detailed, proteomic signature of the cell cycle state of each cell in our sample. Ground truth annotations of the canonical cell cycle phases (G_0_, G_1_, S, G_2_, and M) were assigned to each cell in the sample based on known cell cycle markers. Namely, we used a Gaussian Mixture Model informed by visual inspection of immunofluorescence images to sequentially filter G_0_ cells by low pRB status, followed by M phase cells by high pH3 levels, followed by G_1_ cells by low Cyclin A2 status, and finally S and G_2_ cells via low and high PLK1 expression respectively. We then trained a random forest classifier to identify the top features (other than those used for ground truth annotations) that discriminate among cell cycle phases.

Next, we used the top 8 features along with pRB, pH3, Cyclin A2, and PLK1 to perform manifold learning using Potential of Heat-diffusion for Affinity-based Transition Embedding (PHATE)^31^. This allowed us to generate a two-dimensional cell cycle map that captured the life history of cells as they progress through the cell cycle. We then used Leiden clustering to detect cells that are undergoing endocycling (i.e., cells that go from G_2_ directly to G_0_, bypassing mitosis), informed by visual inspection of feature expression levels on the cell cycle maps. In addition to visualizing the PHATE embedding with overlaid discrete colors corresponding to cell cycle phases, we overlaid color maps representing individual marker intensities. This allowed us to examine how features varied within and across cell cycle phases and, critically, enabled us to identify the molecular factors that govern therapy-induced endocycling.

## RESULTS

Given the importance of administering high, prolonged doses of drug under extinction therapy protocols for cancer patients, it is essential to mitigate the adverse side effects of chemotherapy that often limit dosage in the clinic. Chief among these concerns is nephrotoxicity, particularly for patients with defective DDR pathways^14,15^. As prior work has shown, the mechanism that connects impaired DDR with compromised renal function including tubular atrophy and chronic kidney disease is endocycling^17–20^. Thus, blocking TIE is a promising route to reduce nephrotoxicity and allow patients with DDR impairment to receive more intensive chemotherapy regimens. To elucidate the mechanisms that govern TIE in the kidney, we use cell cycle mapping. Alongside an untreated control, after treating FAN1 KO PTECs with 5µ*M* cisplatin for one hour followed by culture in drug-free media for 2, 4, and 7 days, we used multiplex immunofluorescence imaging and cellular segmentation via deep learning to obtain single-cell measurements of protein levels across 22 key cell cycle effectors. From these measurements, we used manifold learning to generate a two-dimensional cell cycle map that captured transitions through the canonical mitotic cycle and the endocycle (**Figure 2A**). Ground-truth annotation and clustering allowed us to distinguish six cell cycle phases: G_0_ (purple), G_1_ (dark blue), S (green), G_2_ (orange), endocycle (sky blue), and mitosis (red). Cells begin in the purple G_0_ cluster before proceeding into the dark blue G_1_ phase, then into the green S and orange G_2_, and up into the red mitotic phase before progressing into G_0_. We notice a clear divergence of the endocycle from the canonical cell cycle, wherein cells transition from G_2_ into the sky blue endocycle before progressing into G_0_.

**Figure 2:**
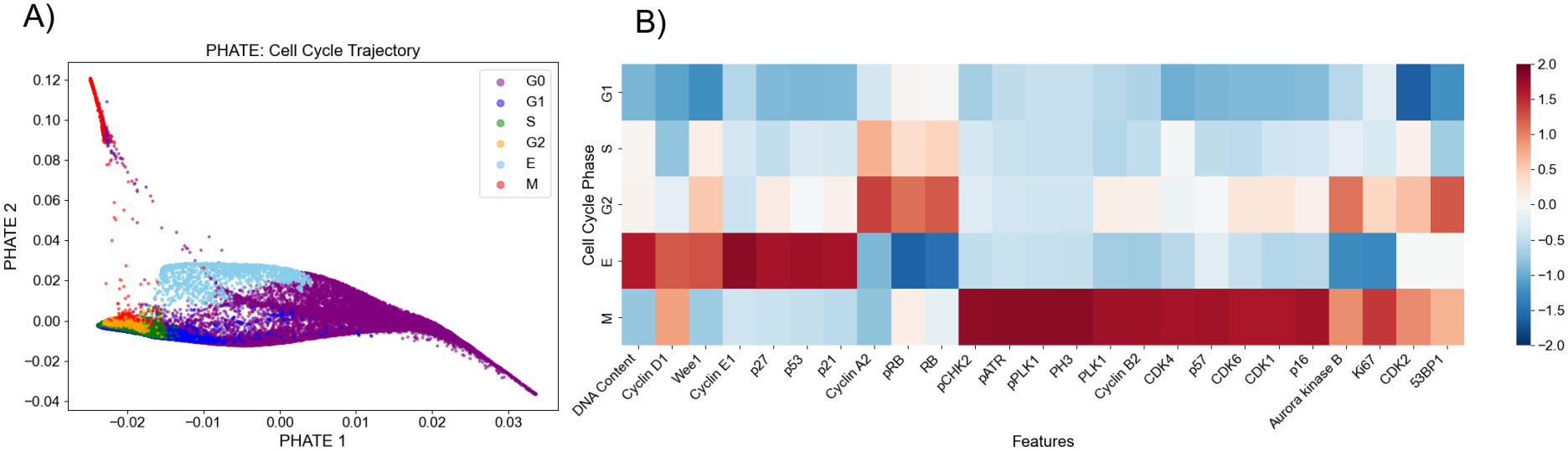
A) Cell cycle map with phases overlaid: G_0_ (purple), G_1_ (dark blue), S (green), G_2_ (orange), endocycle (sky blue), and mitosis (red). B) Heatmap to visualize differential protein expression of all features across all cell cycle phases.

Next, we examined our cell cycle maps to identify key factors that mediate TIE. We overlaid protein levels of five features that most characterized endocycling cells (as identified by our random forest classifier, differential protein expression, and manual cell cycle map interrogation) on top of our cell cycle maps (**Figures 2B, 3A**). First, we recognize that the endocycle is a stress response wherein cells undergo whole genome duplication without mitosis—this can be observed in our maps via the increase in 53BP1 (a DNA damage marker) and the canonical cell cycle inhibitors p21, p27, and p53 as well as the high levels of DNA content and area (**Supplemental Figure 1**). Indeed, untreated FAN1 KO PTECs have the lowest levels of actively endocycling cells and the highest fraction of cells in an arrested state. Two days after cisplatin treatment, we notice that roughly half of cells enter the cell cycle. As the days pass, we notice a greater proportion of cells actively endocycling and simultaneously an increasing fraction of cells occupying an arrested state (**Figure 3B**). Of relevance for drug targets, we also note an increase in Wee1 upon endocycling, which prevents premature mitosis. Cell cycle maps with protein levels across the entire feature set, along with corresponding violin plots that compare expression levels across phases, can be seen in **Supplemental Figures 1 and 2**, respectively.

**Figure 3:**
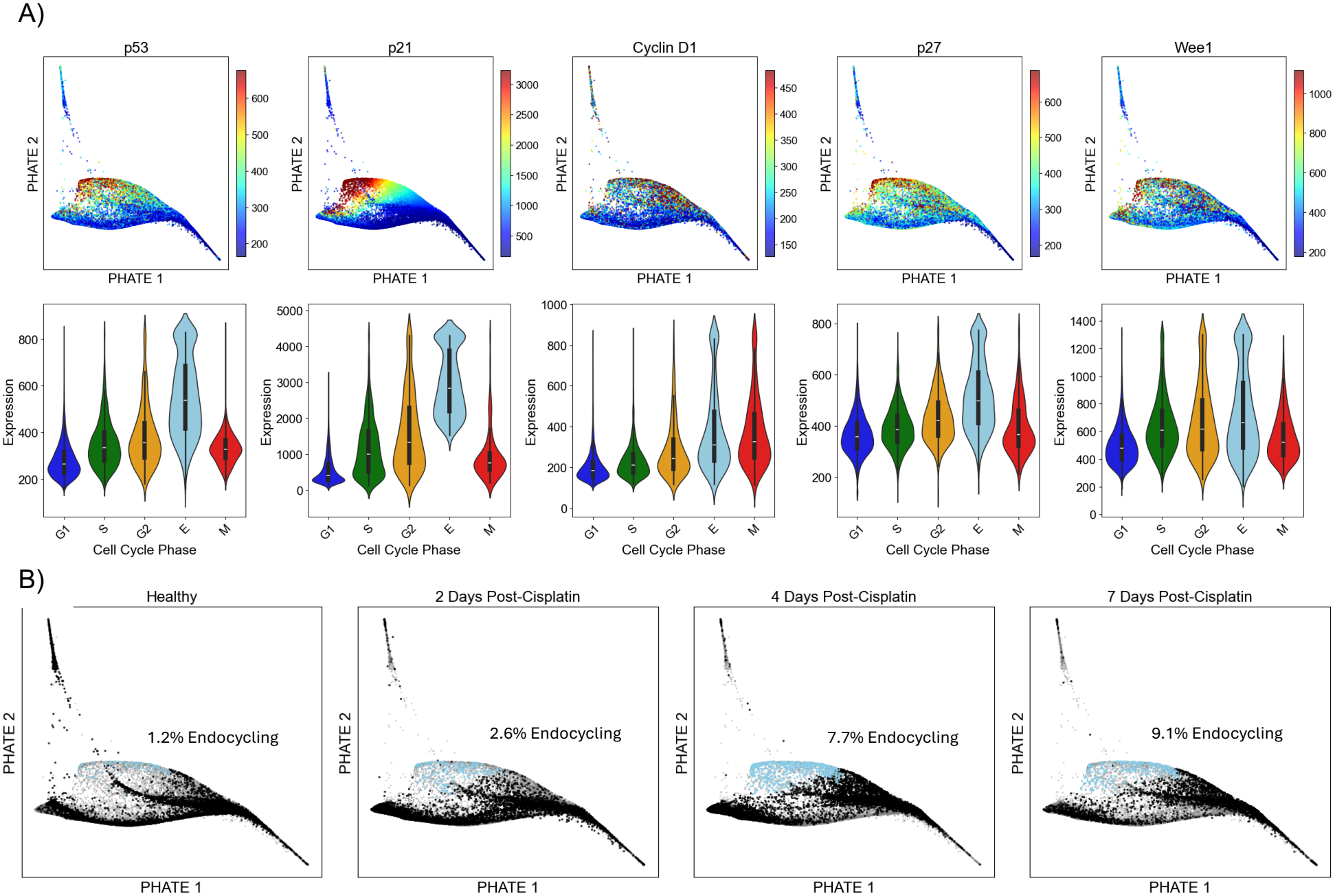
A) Key Proteins Governing the Bifurcation between Endocycling and Mitosis. Warmer colors correspond to higher levels of protein expression whereas cooler colors correspond to lower levels of protein expression. The pathological endocycle is triggered as a stress response and is characterized by a Wee1 mediated inhibition of CDK1 and a switch to CDK2. As the stress is resolved, RAIDD is decreased, and cells can re-enter the cell cycle in G_1_. B) Distribution of Cells Across Cell Cycle Map. Healthy Control cells primarily exist within the canonical cell cycle. After cisplatin is administered, cells are gradually biased towards the endocycle with hardly any cells in mitosis.

From these results, we hypothesize that by inhibiting Wee1 with Adavosertib, we can reduce rates of TIE in FAN1 KO PTECs. To test this hypothesis, we expose FAN1 KO PTECs to 1) drug-free media for five days, 2) 5µ*M* cisplatin for one hour followed by culture in drug-free media for 5 days, and 3) 5µ*M* cisplatin for one hour followed by 1 µ*M* Adavosertib for 5 days. We then fixed and imaged the cells and quantified the proportion of polyploid cells in each sample (**Figure 4**). We found a significant increase in polyploid upon cisplatin treatment, from 12% to 69%. However, administration of the Wee1 inhibitor Adavosertib rescued the effect, restoring the polyploidy frequency back to baseline levels.

**Figure 4:**
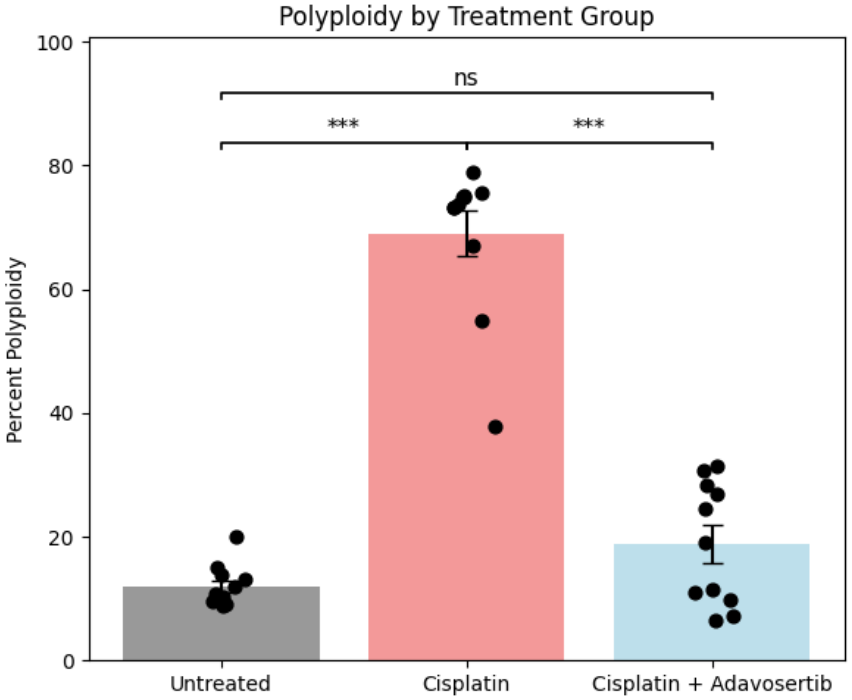
Impact of Cisplatin and Cisplatin + Adavosertib on Polyploidization. Addition of a Wee1 inhibitor restored polyploidization back to baseline levels.

## CONCLUSIONS AND IMPLICATIONS

Nephrotoxicity is a primary cause of dose limitation in cancer treatment, particularly for patients with impaired DNA-damage responses who demonstrate extreme sensitivity to standard chemotherapies such as cisplatin^16^. This limitation becomes especially critical in the context of extinction therapies that require high, prolonged drug dosages to promote cancer eradication. Prior work has shown that the adverse renal effects in patients with DDR that receive chemotherapy is linked to endocycling ^21–26^. In this paper, we developed and used a novel technique called cell cycle mapping, which combines multiplexed immunofluorescence imaging with manifold learning to visualize the paths cell take through the cell cycle, to elucidate the molecular mechanisms and temporal dynamics of PTEC endocycling in response to cisplatin chemotherapy. We identified key proteins that govern the PTEC endocycle (Wee1, p21, p53, p27, and Cyclin E1) and showed that targeting of Wee1 after cisplatin administration reduced the endocycling frequency to baseline levels.

Our findings have two key therapeutic implications. The incorporation of endocycling-targeted therapies in cancer treatment protocols for patients with DDR-impairment may provide protective effects against nephrotoxicity. Importantly, this may allow clinicians to administer more intensive and prolong chemotherapy regimens, allowing for effective implementation of extinction therapy protocols that these patients are often excluded from. In addition, prior work has shown that endocycle-targeting therapies can block evolutionary rescue in cancer cell populations exposed to therapy and prevent therapeutic resistance from arising ^17,19,32–40^. Thus, endocycle-targeting therapies have a dual benefit: preventing adverse renal side effects and minimizing the likelihood of cancer cell persistence and adaptation, killing two birds with one stone.

